# Automated Optimisation of Bioprocesses Using Machine Learning and Sequential Steady States in Perfusion Culture

**DOI:** 10.64898/2026.12.14.773998

**Authors:** Matteo Planchestainer, Corentin Briat, Chen Liu, Pascal Wӓchter, Robert Berisha, Nicholas Bianchini, Hyerim Park, Ian Cornish, Sneha Arora, Andrew Dean, Colin Jaques, Thomas K. Villiger

## Abstract

Perfusion cell culture offers space-time yield advantages over fed-batch processes, but its complex operation complicates efficient screening with representative scale-down models. Here, we present a machine learning-aided optimisation framework combining sequential steady-state perfusion operation, automated data integration, and iterative model retraining to accelerate bioprocess development, named Experiment-Capture-Model-Optimise (ECMO). The approach was implemented on a 24-parallel Sartorius Ambr® 250 perfusion bioreactor platform and demonstrated on two CHO cell lines producing monoclonal antibodies. The framework integrated online and offline process data into a unified database, generating steady-state descriptors from each operating period. Predictive ML models were retrained after each steady state using historical and new data, recommending better-performing operating conditions. Nine controllable variables (pH, temperature, perfusion rate, and six media supplements) were optimised across four consecutive steady-state phases. Unlike conventional DOE strategies, the method continuously updated process knowledge during experimentation, enabling adaptive navigation of the process landscape within a single bioreactor campaign. This approach achieved a cell-specific productivity increase of up to 4-fold and 3-fold for the two cell lines. Independent validation experiments reproduced these gains under constant operating conditions, confirming that improvements stemmed from optimised settings rather than accumulated shift in culture behaviour. These results highlight the potential of iterative ML-guided bioprocess optimisation, underscoring that predictive modelling alone is insufficient, without rapid data integration and fast analytical feedback, to translate new information into timely operating decisions.

## 1 Introduction

The pharmaceutical industry is experiencing rapid growth, driven by increasing demand for biologics such as monoclonal antibodies (mAbs), bispecific antibodies, and other recombinant protein therapeutics.[1] Mammalian cell lines, and in particular Chinese Hamster Ovary (CHO) cells, remain the dominant production platform for these products because of their robust growth characteristics, scalability, and ability to perform human-like post-translational modifications.[2] Despite decades of advances in cell line engineering and cultivation technologies, media formulation and process development continue to represent major bottlenecks in the transition from discovery to commercial manufacturing.[3] A central challenge in modern bioprocess development is the identification of optimal operating conditions within a complex process space. Cell culture performance is influenced by a large number of interacting variables, including medium and feed composition, feeding strategy, temperature, pH, etc. The dimensionality of this problem continues to increase as more variables are addressed in the optimisation effort. Media and feed formulations alone may contain more than 70 components, each potentially interacting with others in nonlinear and cell line-specific ways.[4] Consequently, the number of possible experimental combinations rapidly exceeds what can realistically be tuned using traditional trial-and-error approaches, One-Factor-at-a-Time (OFAT), or conventional design-of-experiment (DOE) methodologies.[5]

To address these challenges, high-throughput (HTP) process development platforms have become an essential component of modern upstream development. Automated small-scale bioreactor systems enable the parallel execution of large experimental campaigns while maintaining representative process control and monitoring capabilities.[6] For example, the Sartorius Ambr® 250 platform provides 24 parallel bioreactors with perfusion and monitoring capabilities comparable to larger-scale systems.[7] These technologies significantly increase experimental throughput and generate rich multidimensional datasets.[8] However, the ability to extract actionable knowledge from these datasets has not progressed at the same pace as data generation itself. The rapidly growing volume and complexity of process data increasingly exceed the capacity of conventional statistical approaches and human-driven decision making. As a result, machine learning (ML) and hybrid modelling approaches are emerging as key technologies for next-generation bioprocess development.[9], [10] Recent studies have demonstrated the potential of data-driven models to predict process outcomes, identify critical process parameters, guide experimental design, and accelerate process optimisation.[11], [12] Furthermore, *in silico* predictive models represent a natural progression towards more efficient and knowledge-driven process development.[13] These modelling approaches offer the potential to reduce experimental burden, accelerate decision making, and ultimately transform process development from a predominantly empirical activity into a predictive engineering discipline. Despite this progress, most reported applications remain focused on static optimisation problems where experimental conditions are selected before a study begins and revised only after its completion. In contrast, several adjacent scientific disciplines have already adopted closed-loop, model-guided experimentation strategies in which surrogate models and active-learning algorithms continuously determine the most informative next experiment. Machine-learning-guided directed evolution routinely navigates complex protein fitness landscapes, [14], [15] *Bayesian optimisation* is widely applied to reaction and catalyst optimisation,[16], [17] data-driven models support compound discovery workflows,[18], [19] and self-driving laboratories integrate prediction, robotic execution and model updating into a unified experimental cycle.[20], [21], [22]

This concept has been formalised through the digital replica framework. Here, digital models, digital shadows and digital twins are distinguished according to the degree of integration and bidirectional information exchange between physical and virtual systems rather than by the specific modelling methodology employed.[23] Bioprocessing has increasingly adopted this terminology,[24], [25] and early demonstrations of autonomous bioprocess development are beginning to emerge. Examples include robot-executed cell culture development[26] and self-driving perfusion process development on the Sartorius Ambr® 250 platform coupling *Bayesian* experimental design with a cognitive digital twin.[27] In comparison, conventional response-surface methodologies applied on similar experimental platforms remain limited to the exploration of only a few variables at a time.[28] The underlying algorithms required for autonomous experimentation are largely mature and transferable. The remaining challenge lies in the integration of instrumentation, data management, process analytics, and decision-making systems into a unified workflow. Adapting and integrating these established approaches, rather than developing entirely new methodologies, may therefore represent the most direct path towards autonomous bioprocess development. Historically, fed-batch cultivation has been the preferred manufacturing mode for therapeutic protein production because of its operational simplicity, process robustness and established regulatory track record. However, growing pressure to increase productivity, reduce manufacturing costs, and preserve the integrity of unstable and sensitive biologic products has renewed interest in intensified and continuous manufacturing strategies such as perfusion processes. By maintaining cells at high viable cell densities through continuous nutrient supply and simultaneous removal of inhibitory metabolites, perfusion cultures can achieve higher productivity and improved preservation of product integrity through reduced residence time.[29] Nevertheless, these gains are accompanied by increased operational complexity and a larger multidimensional process space that must be characterised and optimised.[30] This operational mode complexity also limits the predictive power and representativeness of conventional scale-down models, reinforcing the need for data-driven process development strategies that can accelerate learning and reduce the experimental effort required to navigate the high-dimensional design space.

Despite the time-dependent process parameter inputs of traditional fed-batch processes, such as differences in feed amounts and temperature or pH shifts, these cultures are run to a defined, finite endpoint, and most development approaches consequently evaluate performance based on terminal measurements rather than exploiting the transient process dynamics generated along the way. In contrast, perfusion systems, particularly when operated towards a (quasi-)steady-state, are governed by comparatively stable process parameters, yet generate a continuous stream of process data rather than a single terminal readout. Exploiting this continuous, information-rich character requires optimisation frameworks capable of learning from ongoing experimentation and translating new information into improved operating decisions within relevant process timescales. A prerequisite for such frameworks is the rapid integration of process data: online measurements, offline analytics, and product observations must be converted into process descriptors quickly enough to inform subsequent decisions. Automated integration into a unified, standardised database is therefore a core element of the overall optimisation framework when coupled with autonomous decision-making approaches.[31] In addition, perfusion cultures allow controlled perturbation of a steady-state process and monitoring of its transition to a new steady state within the same cultivation. This enables multiple sequential learning experiments during a single run, whereas fed-batch development requires a new cultivation for each condition evaluated.

However, closed-loop and ML-guided optimisation of perfusion processes remains largely unexplored. Gadiyar *et al.* recently demonstrated a self-driving laboratory approach for mAb-producing perfusion cultures, in which a machine learning feedback loop iteratively adjusted stirring speed and temperature to maximise viable cell density.[27] While this study represents a promising proof of concept for autonomous, feedback-driven perfusion process development, the optimisation was restricted to simple parameters (*i.e.,* temperature and stirring speed) and targeted cell concentration rather than a product metric. Moreover, operating conditions were updated every 1–2 days, a timeframe substantially shorter than the 4–7 days typically required for a perfusion culture to reach a new steady state,[32] raising the possibility that the reported responses reflect transient rather than steady-state behaviours. Hence, whether ML-guided strategies can be extended to a higher-dimensional design space encompassing a broader set of critical process parameters, including media composition, while directly optimising productivity under properly established steady-state conditions, remains an open question.

In this work, we present a rolling Experiment-Capture-Model-Optimise (ECMO) framework based on sequential steady-state operation, data collection and engineering, and machine learning-guided decision making (Figure 1). Rather than treating process development as a collection of isolated experiments, the proposed approach continuously incorporates information generated at each steady state to update process understanding and identify the next optimal operating condition. By combining high-throughput experimentation, automated data integration, data-driven modelling, and iterative process adaptation, the framework enables efficient navigation of complex bioprocess landscapes defined by three process variables and six media components while maximising the information obtained from every cultivation run. The approach was applied to two of Lonza’s proprietary CHO cell lines, 1D11 and 5B10, producing two mAbs. The former cell line produces an easy-to-express mAb, while the latter produces a difficult-to-express one. The objective was to accelerate process optimisation, reduce experimental burden and establish a foundation for future autonomous bioprocess development workflows.

**Figure 1.**
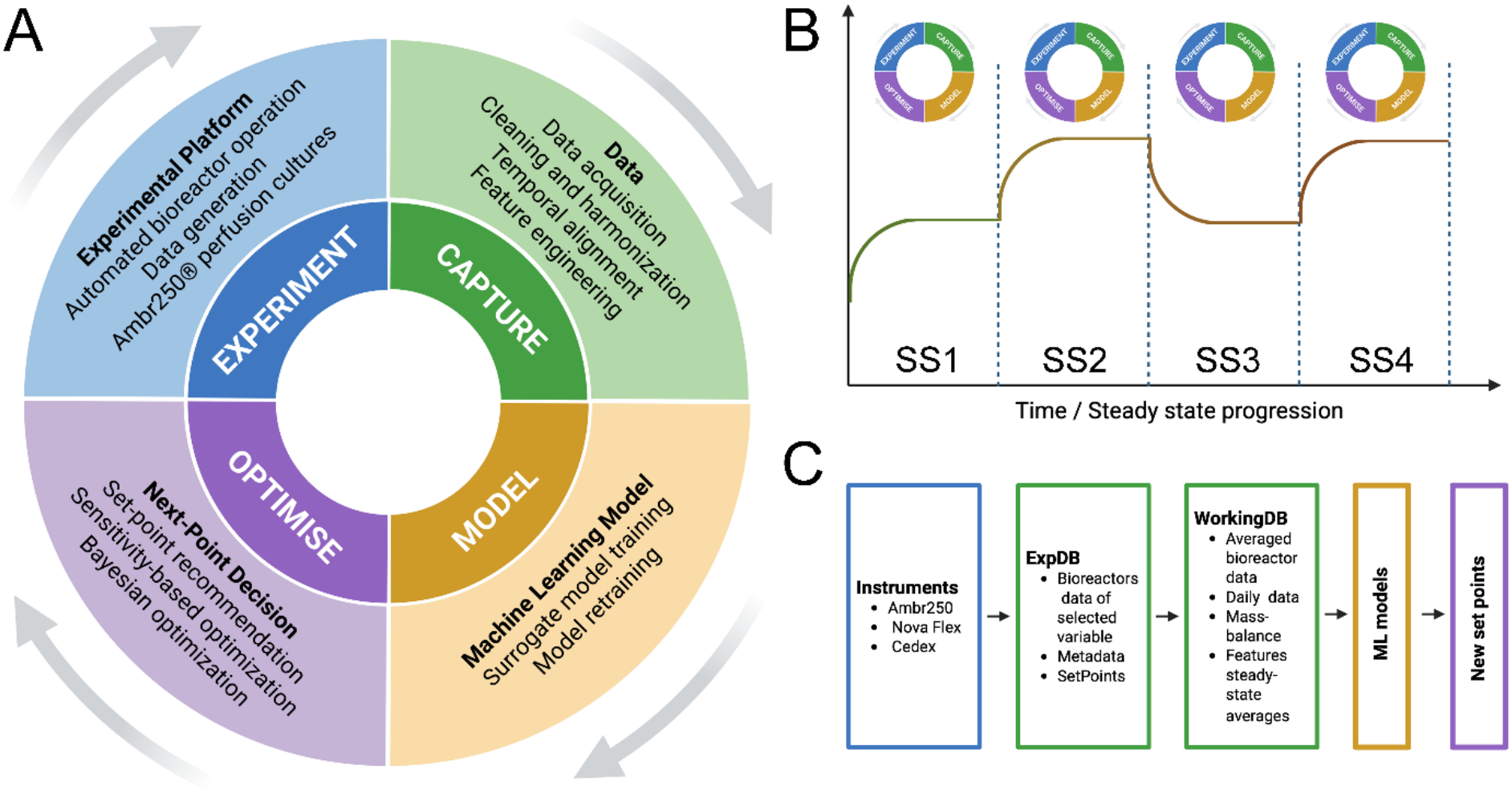
**–** ECMO (Experiment–Capture–Model–Optimise) workflow for machine learning-guided optimisation of perfusion cultures (A). Experimental data generated on the Ambr® 250 platform were automatically collected, curated, and transformed into engineered features for model training. The machine learning model was continuously updated as new steady-state observations became available and was subsequently used to recommend operating conditions for the next experimental cycle through *sensitivity-based* (SB) and *Bayesian optimisation* (BO) strategies. The framework thus establishes an iterative learning loop between experimentation, data engineering, model development, and process optimisation. This cycle was repeated across successive steady states (SS) (B), with data flowing from instruments through two databases (Experimental data into ExpDB; down-sampled, cleaned, and engineered data into WorkingDB) to support ML model training and new set-point generation (C).

## 2 Materials and methods

### 2.1 Data acquisition and integration

Online data from the 24 bioreactors and the Nova Flex analyser were transferred automatically to a process historian over an OPC-UA interface and retrieved by a Python supervisory layer through the (REST) PI WebAPI (Aveva®). Offline antibody concentration was parsed from instrument *.csv files. Data were held in two SQLite databases, an append-only experimental database preserving what the instruments reported and a working database holding every derived quantity, so that cleaning remains reversible and every result recomputable from the raw record (Figure S1). Data cleaning and preprocessing were performed in Python 3.12 using the Pandas 2.2.0 package [33]. Procedures included outlier detection based on predefined thresholds and duplicate-record identification, handling of missing values by interpolation, timestamp alignment, and feature engineering, following the calculation conventions proposed by *Bausch et al.*[34]

Cell-specific productivity (qP_cell_) was obtained from a mass balance (1) on the antibody over each vessel. Writing [mAbS] for the antibody concentration in the bioreactor, [mAbP] for the concentration in the permeate leaving through the cell-retention device, and V for the working volume,

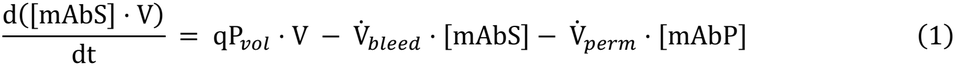

The viable cell volume (VCV), used both as a model input and in φ, was computed (2) from the mean cell diameter (d) and expressed as a percentage of the working volume,

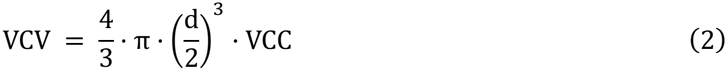

Integrating over one culture day (Δt = 24 h, V = 0.23 L) and correcting for the viable cell volume (VCV) through the cell-free fraction φ = 1 – VCV/100 gives the volumetric productivity (3),

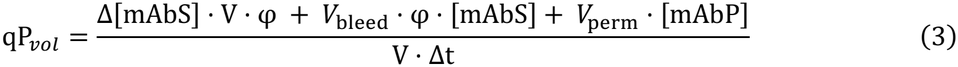

where Δ[mAbS] is the change in vessel concentration over the day and V_bleed_ and V_perm_ are the volumes removed through the bleed and the permeate. The cell-specific productivity follows by normalising to the viable cell concentration (VCC) (4),

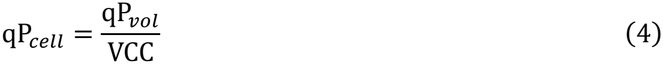

Specific rates of the metabolites X (e.g., lactate, ammonia) follow the same balance (5), except that these species cross the filter freely, so their permeate and vessel concentrations are equal and the two outlet streams combine,

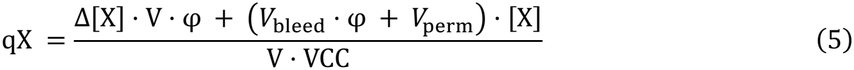

with an additional term V_feed_·[X]_feed_ for glucose, which is fed while being consumed. VCC was corrected for the dilution caused by the daily bleed and sampling compensation (6),

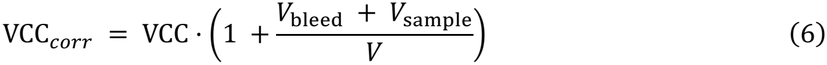

and the cell-specific growth rate (µ) was obtained as (7),

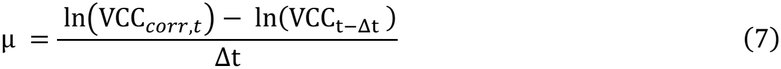

The optimisation target combined productivity (8) and culture health (9): cell-specific productivity was first normalised to the mean value of the corresponding cell-line control,

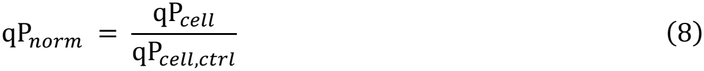

The objective maximised at each cycle was then,

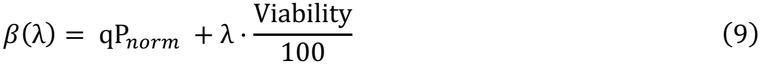

where the culture viability is in per cent and λ weights viability against productivity. The limiting cases are pure normalised productivity at λ = 0 and pure viability, *β* = CV/100, as λ tends to infinity. A family of models was trained over λ ∈ {0, 0.01, 0.1, 1, ∞} so that the trade-off could be inspected at each cycle, and a value of λ = 0.1 was used for the deployed recommendations.

Another metric used to evaluate process performance was the space-time yield (STY), derived from the cell-specific productivity and expressed in g L^-1^ day^-1^ (10) relative to the vessel working volume,

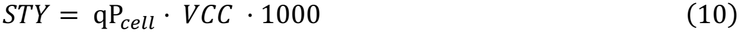

### 2.2 Model training and set-point recommendation

Extremely randomised trees regressor (ExtraTreesRegressor)[35] models (100 estimators) were trained using steady-state observations from the current and historical campaigns to predict *β* from the measured process state and nine controllable set-points (Table S1). Separate models were developed for each cell line. Model training data comprised all available steady-state observations for the corresponding cell line, and models were retrained after each newly acquired steady state. Models were implemented in Python using the scikit-learn machine learning library.[36] Model performance was assessed by comparing predicted and experimentally observed *β* values.

*Sensitivity-based optimisation (SB) Sensitivity-based optimisation (SB)* was applied by evaluating model predictions at ±ε around the current reactor condition for each controllable variable while all remaining inputs were fixed at their measured values. One-sided finite differences and a central difference were calculated from the resulting predictions. A direction of adjustment was accepted only when the two one-sided finite differences were consistent in sign and exceeded a dead-band threshold of 10^-4^. Variables that did not satisfy these criteria or were predicted to be at a local optimum were not modified. For accepted variables, only the direction of change was used. Set-points were adjusted by a fixed, feature-dependent increment of ±ε and constrained to the predefined feasible operating range. The step sizes were dynamically chosen to be between 5 and 25% of the maximum range, the latter having been chosen based on process knowledge.

The *Bayesian optimisation (BO)* was applied to four bioreactors. The trained ExtraTreesRegressor model was used as a surrogate model and optimised over the bounded nine-dimensional operating space using the ProcessOptimizer package.[37] The negated model prediction served as the optimisation objective. For each reactor, 100 optimisation iterations were performed, and the ten highest-ranking candidate conditions were retained. Candidate solutions were generated for multiple values of the weighting parameter λ and visualised as predicted productivity versus predicted viability (Figure S1). For each cell line and optimisation cycle, the candidate condition with the highest predicted target-function value was selected for experimental execution in the corresponding reactor.

### 2.3 Media preparation

Proprietary Lonza subculture, batch, and perfusion media were each prepared by dissolving the corresponding powdered formulation in Milli-Q water and sterile-filtering through a 0.22 μm membrane filter. pH was checked for reference only and accepted as correct at a value of 6.995 ± 0.165. A total volume of 10 L was prepared for the subculture and batch media, and approximately 200 L was prepared for the perfusion medium, for each Ambr® 250 experimental campaign (full deck / 24 bioreactors). For media optimisation studies, concentrated stock solutions for bolus additions of aurintricarboxylic acid (ATA), pyruvate (Pyr), succinic acid (SA), manganese (Mn), arginine (Arg), and sodium butyrate (NaBu) were prepared separately (Table S2) and sterilised using a 0.22 μm bottle-top vacuum filter (Corning, USA). Stock solutions were prepared using Milli-Q water and adjusted to approximately neutral pH where required. For the validation run, ATA, Pyr, SA, Arg, and NaBu were added directly to the powdered medium before solubilisation, while Mn was added from a 200 μM stock solution, at the concentrations specified in Table S3.

### 2.4 Ambr® 250 culturing

Cryopreserved cell banks of the 1D11 and 5B10 cell lines were thawed and expanded in culture containers at 36.5 °C, 5% CO_2_, 140 rpm with 2.5 cm amplitude prior to bioreactor inoculation. Cells were maintained in the exponential growth phase to generate sufficient biomass for Ambr® 250 inoculation. Viable cell concentration (VCC) and viability were monitored using a Vi-CELL Blue cell viability analyser (Beckman Coulter, USA). Following inoculum preparation, cultures of each cell line were used to inoculate 12 Ambr® 250 bioreactors (Sartorius, Germany) containing a 230 mL working volume at a target VCC of 0.5 × 10^6^ viable cells mL⁻¹. Following inoculation, all bioreactors were operated using standard process conditions: pH set-point of 6.9 controlled through CO_2_ and NaHCO_3_, a temperature of 36.5 °C, a minimum dissolved oxygen tension (DOT) of 40%, and a constant agitation rate of 500 rpm. Cultures were maintained in batch mode for the first three days of cultivation, after which perfusion was initiated. The perfusion rate was controlled as vessel volumes per day (VVD) and increased proportionally with VCC (VVD: VCC = 1 : 60 × 10^6^ cells mL^-1^) to support cell growth up to a target density of 60 × 10⁶ viable cells mL^-1^. Cell density was regulated using an automated bleed strategy to maintain the target cell concentration throughout the perfusion. Upon reaching the target cell density and subsequent steady-state operation, process optimisation or validation experiments were initiated. Process optimisation studies evaluated the effects of three process parameters (pH, temperature, and VVD) and six medium supplements: ATA, Pyr, SA, Mn, Arg, and NaBu. Supplements were introduced either as bolus additions for optimisation or through dedicated perfusion medium formulations supplied in aseptically connected weldable media bags for validation.

### 2.5 Analytical assays

In-process samples were collected daily during the Ambr® 250 run to monitor culture performance and product formation. The automated at-line sampling system withdrew 500 μL of culture and analysed the samples using a BioProfile FLEX2 (Nova Biomedical, USA). The full cell culture chemistry panel included glucose, lactate, glutamine, glutamate, ammonium, sodium, potassium, calcium, pH, pCO_2_, pO_2_, and osmolality. In addition, the integrated cell density and viability (CDV) module was used to determine viable cell concentration (VCC), total cell concentration (TCC), culture viability, and average cell diameter. VCC and viability measurements obtained from the Nova analyser were verified weekly by offline analysis using a Vi-CELL cell viability analyser (Beckman Coulter, USA). For product quantification, 500 μL samples were withdrawn from both the bioreactor and the perfusion harvest line using sterile syringes. Cells and cell debris were removed by centrifugation for 15 min at 4000 g. Antibody concentration was determined using a Cedex® Bio HT Analyzer (Roche Diagnostics, Switzerland) employing a human IgG immunoturbidimetric assay with turbidity measured photometrically at 340 nm. Product concentration measurements were further verified using Protein A HPLC.

## 3 Results and Discussion

### 3.1 Data Pipeline and Model Development

An ECMO (Experiment-Capture-Model-Optimise) rolling machine-learning framework (Figure 1A) was implemented in which each steady state was reduced to a single observation, defined as the mean of all 40 variables (Table S1) over the final three days of the steady state. Each newly generated observation was added to the training dataset and used to retrain the predictive model of process performance. The framework combined data from the current campaign with historical observations from previous studies (three Ambr® 250 runs), allowing the model to evolve as new information became available. Following retraining, the model was queried to evaluate candidate set-point combinations and rank them according to their predicted target. This formulation is conceptually similar to recommender systems, in which candidate actions are scored and prioritised while balancing exploration and exploitation.[38]

The ECMO relied on extensive preprocessing of online and offline process data (Figure S1). Process variables were generated at different sampling frequencies, ranging from seconds for online sensors to one measurement per day for several analytical assays (Table S1). Furthermore, the process historian (Aveva® PI System) records only value changes, making it difficult to distinguish missing values from unchanged measurements. To generate a coherent dataset, all process variables were resampled onto a common 10 min grid and forward filled (the most recent available value was carried forward until a new measurement became available), pump totalisers were aggregated by maximum and other signals by mean, and duplicate daily values were filtered with an empirical day-over-day tolerance of 10%. Rejection was preferred to smoothing because one erroneous point propagates into a steady-state average and hence into a single training row. Finally, steady-state averages were calculated from the final three days of each operational period. This strategy prioritised robustness over maximal data utilisation, ensuring that individual erroneous measurements did not disproportionately influence model training.

One of the optimisation targets was the cell-specific productivity (qP_cell_), rather than product concentration. In perfusion cultures, product concentration may be strongly affected by product retention and membrane ageing, potentially increasing measured product concentration without reflecting genuine improvements in cellular productivity.[34] Culture viability was included as an indicator of culture health and combined with the normalised qP_cell_ in a composite objective function, *β*, using a weighting factor λ (9). Because qP_cell_ provides a direct measure of cellular production performance and can be determined from reactor mass balances, *β* was selected as the optimisation objective used by the recommendation algorithms.

Separate extremely randomised trees regressor (ExtraTreesRegressor) models were developed for each cell line using 105 historical steady-state observations together with data generated during the optimisation campaign (see 3.2). Prior to model selection, a range of machine learning regression algorithms was benchmarked to predict qP_norm_ on the historical data (test and training data 1:5 random split). The ExtraTreesRegressor exhibited the highest predictive performance, achieving an R² of 0.494 and an RMSE of 0.620. Similar results were obtained with LassoCV, LassoLarsCV, and LarsCV (R² ≈ 0.49), indicating that both nonlinear ensemble methods and regularised linear approaches were able to capture the underlying process behaviours. Despite the rather low R², the ExtraTreesRegressor provided the best overall balance of predictive accuracy and robustness and was therefore selected as the final modelling framework (Table S4). Furthermore, this ensemble method is well known to be suited to high-dimensional, small-sample datasets typical of bioprocess development, where the number of experimental conditions is inherently limited by resource and time constraints. Its use of randomised splits across multiple decorrelated trees confers robustness to noise and reduces the risk of overfitting compared to single-tree or less-regularised ensemble methods, while requiring minimal hyperparameter tuning. ExtraTreesRegressor has similarly been reported to perform well in other bioprocess and biological modelling applications involving noisy, limited, and high-dimensional data.[39]

The models were subsequently retrained after each newly completed steady state. Model inputs consisted of the measured process state together with the nine controllable operating parameters explored during the campaign (Table S1). Independent models were preferred over a pooled model because the two cell lines differed substantially in baseline productivity and physiological characteristics. From an optimisation perspective, the primary requirement was not perfect prediction of absolute productivity values but accurate representation of the local response surface. The subsequent recommendation strategy relies predominantly on relative comparisons between neighbouring operating conditions. Consequently, the model needed to identify whether a small change in a process variable was likely to improve or reduce performance, rather than predict the exact magnitude of that change. This distinction is important because process optimisation depends principally on locating productive regions of the operating space, whereas accurate calibration of the response is of secondary importance.

The *sensitivity-based* (SB) approach was first evaluated on a synthetic process space of β to validate the gradient’s capacity to guide a trajectory towards optimal regions (Figure 2). Recommendations were generated using a weighting factor of λ = 0.1, which appeared to be the most suitable value based on the analysis of the objective level set and associated gradient (Figure S2). Step sizes ε were constrained to approximately 5–25% of each parameter’s operating range (Figure 2A), as this balance was empirically selected to avoid two failure modes: excessively small steps limit exploration of the response landscape within a practical number of iterations (Figure 2B), while excessively large steps risk abrupt shifts in operating conditions that could compromise cell culture performance (Figure 2C). The clearest assessment of the model’s ability to correctly characterise the local response surface and generate meaningful optimisation directions was obtained from the control reactors, which remained at constant operating conditions throughout the study. Because these reactors did not experience intentional directional changes, they provided a stable benchmark for evaluating whether the model correctly captured process behaviour over time.

**Figure 2.**
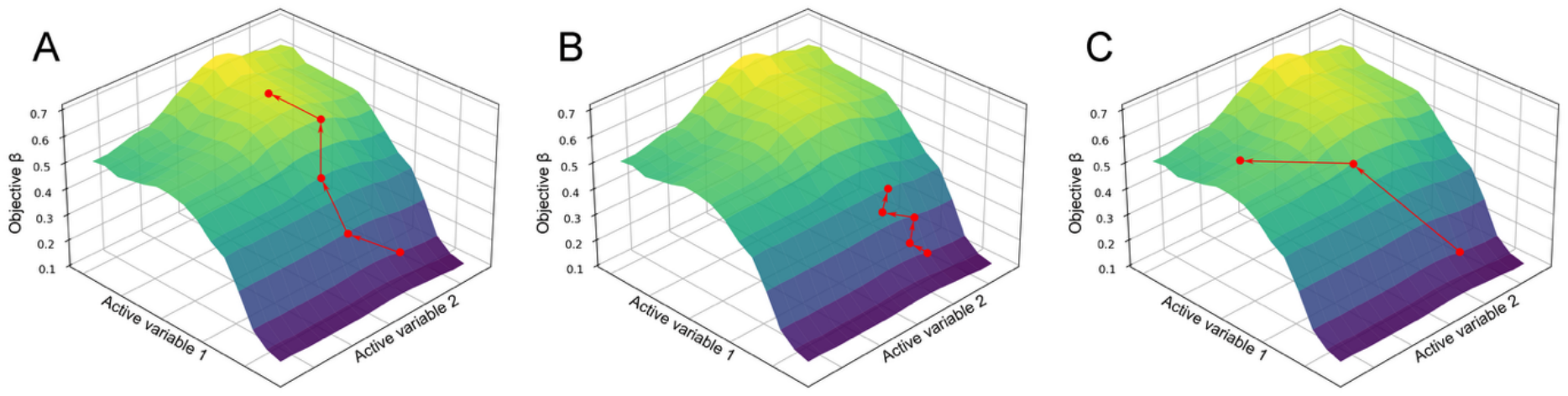
**–** Response surface visualisation of a synthetic objective function (*β*) used to benchmark the *sensitivity-based (SB)* optimisation approach under different step-size regimes. *β* was generated from a predefined nine-factor polynomial objective function evaluated on a regular parameter grid. A multidimensional interpolator was subsequently constructed from the sampled response space to approximate continuous process behaviour, and Gaussian-distributed noise was added to interpolated estimates to mimic experimental variability encountered in bioprocess development. The displayed surface corresponds to a two-factor projection of the nine-dimensional response space, with all non-displayed variables fixed at their mean operating values. The overlaid red trajectories represent the sequence of operating conditions explored by the SB optimisation routine as it ascends the response landscape towards the global optimum, using ε equal to (A) 5–25%, (B) <5%, and (C) >25% of the parameter boundaries.

### 3.2 Optimisation campaign

The optimisation study investigated nine variables comprising three process parameters (pH, temperature, and VVD) and six medium supplements: aurintricarboxylic acid (ATA), pyruvate (Pyr), succinic acid (SA), manganese (Mn), arginine (Arg), and sodium butyrate (NaBu). These variables were selected based on their potential to influence cell growth, metabolism, and production performance. Pyruvate and succinic acid are key glycolytic and TCA cycle intermediates that enhance carbon and energy metabolism. Arginine was included due to its dual role as an essential amino acid and a key metabolic nutrient supporting nitrogen metabolism.[40] Manganese is a trace element with known effects on protein post-translational modifications.[41] Sodium butyrate is widely used to enhance recombinant protein production through cell cycle arrest and altered gene expression.[42] Finally, ATA was included as an emerging productivity enhancer due to its reported ability to increase product titres in mammalian cell cultures.[43] Twenty-four Ambr® 250 bioreactors were equally divided between two CHO cell lines. Following a common growth phase under platform conditions (Lonza medium, pH 6.9, temperature 36.5 °C), cultures were maintained at a VCC of approximately 60 × 10^6^ cells mL^-1^. Subsequently, eleven reactors were assigned starting conditions using Latin hypercube sampling (LHS) to ensure broad coverage of the nine-dimensional design space.[44] Process parameters were controlled through instrument set-points, while medium supplements were added as boluses three times daily, enabling flexible and independent adjustment across reactors. Each steady state was maintained for five days. Online process data and offline analytical measurements were integrated daily to monitor culture performance. At the end of each 5-day cycle, the dataset was updated, ML models were retrained, and new operating conditions predicted to maximise *β* were implemented into the Ambr® 250 controlling software for the subsequent steady state. This iterative procedure was repeated across four consecutive steady-state phases. To benchmark the gradient-based strategy, a subset of bioreactors (two per cell line) was operated using *Bayesian optimisation (BO)*, which explores the design space more globally and can propose larger parameter changes between iterations. Recommendations were generated using a model trained on the complete historical and experimentally generated dataset available at the time of optimisation, including data originating from both SB- and BO-operated reactors.[45], [46]

Control reactors maintained under standard conditions showed stable performance throughout the study, demonstrating the robustness of the underlying process. In contrast, reactors subjected to ML-guided optimisation exhibited substantial increases in productivity (Figure 3A). Despite experimental variability, maximum observed qP_norm_ values increased by up to six-fold for 1D11 in Bioreactor 3 (Figure 3B) and four-fold for 5B10 in Bioreactor 4 by the end of the fourth steady state (Figure 3C), indicating a pronounced improvement in productivity over the course of the optimisation campaign. The ML model successfully captured the overall productivity trends observed experimentally. Predicted qP_norm_ trajectories closely followed measured values (dashed line in Figure 3B, 3C, S3), particularly during the first optimised steady state, which was predicted exclusively using historical data.

**Figure 3.**
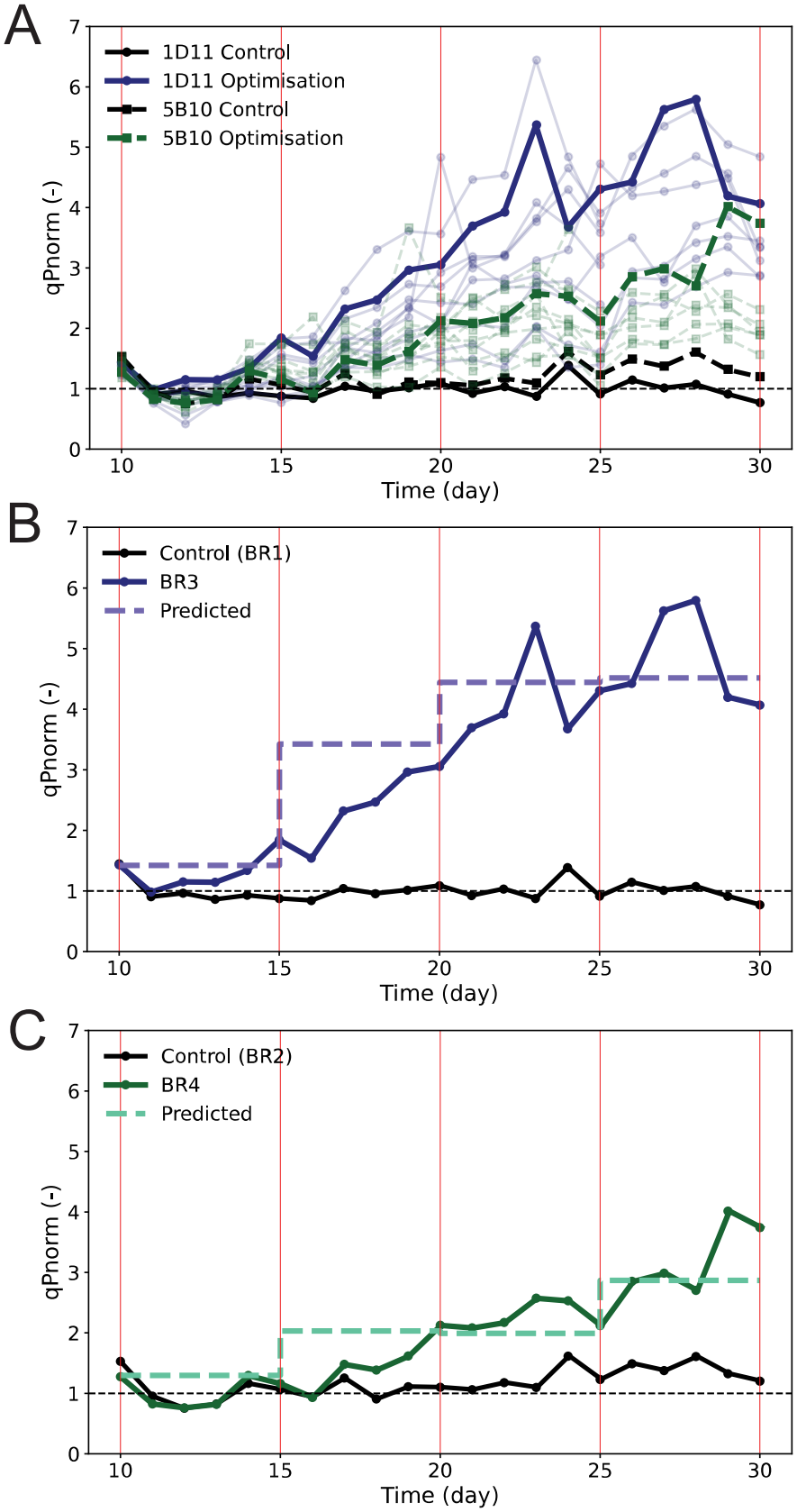
**–** Normalised cell-specific productivity (qP_norm_) trends for 1D11 (blue, solid lines – 12 bioreactors) and 5B10 (green, dashed lines – 12 bioreactors) cultures operated under steady-state perfusion conditions (A). Productivity values were normalised to the respective average control cultures. Individual bioreactor runs are shown as separate traces, with control cultures (BR1 and BR2) in lighter colours and BR3 (B) and BR4 (C), the best performing, in darker colours (separated plot in Figure S3). Vertical red lines denote transitions between operating steady states. Following an initial adaptation phase (days 0-10), Steady State 1 was maintained from days 10-14, Steady State 2 from days 15-19, Steady State 3 from days 20-24, and Steady State 4 from day 25 onwards.

Predictive accuracy decreased during the later steady states despite the progressive inclusion of newly generated training data, with the RMSE increasing from 0.054 in SS1 to >0.45 in all subsequent steady states. A likely explanation is that the introduction of media additives progressively moved the cultures away from the historical operating space used for model training, thereby increasing the degree of extrapolation required by the model. In addition, the limited number of new observations available at each optimisation cycle, together with the increased biological variability observed at later steady states, may have reduced the signal-to-noise ratio of the training data. This interpretation is consistent with the larger experimental standard deviations observed during the final steady states (Figure 4A). Despite the reduction in point-prediction accuracy, SHAP analysis provided useful insight into the variables associated with model predictions within each steady state (Figure 4B). The relative importance of process parameters changed substantially throughout the optimisation campaign. In SS1, variability in qPnorm was primarily associated with operational parameters such as VVD_SP and pH. In contrast, media additives such as Pyr, NaBu, Arg, and ATA emerged among the most influential features in later steady states. This shift should not be interpreted as evidence that these additives suddenly became biologically important. Rather, the initial SS1 model was trained largely on historical data that contained little or no variation in these factors, limiting its ability to attribute predictive importance to them. As the optimisation campaign progressively explored additive concentrations and generated new observations, the models gained sufficient information to estimate their contribution to qP_norm_ variation. Consequently, SHAP analysis should be interpreted primarily within each steady state and as a description of the variables contributing to model predictions, rather than as a direct measure of causal biological importance or as a quantitative comparison of feature importance across steady states.

**Figure 4.**
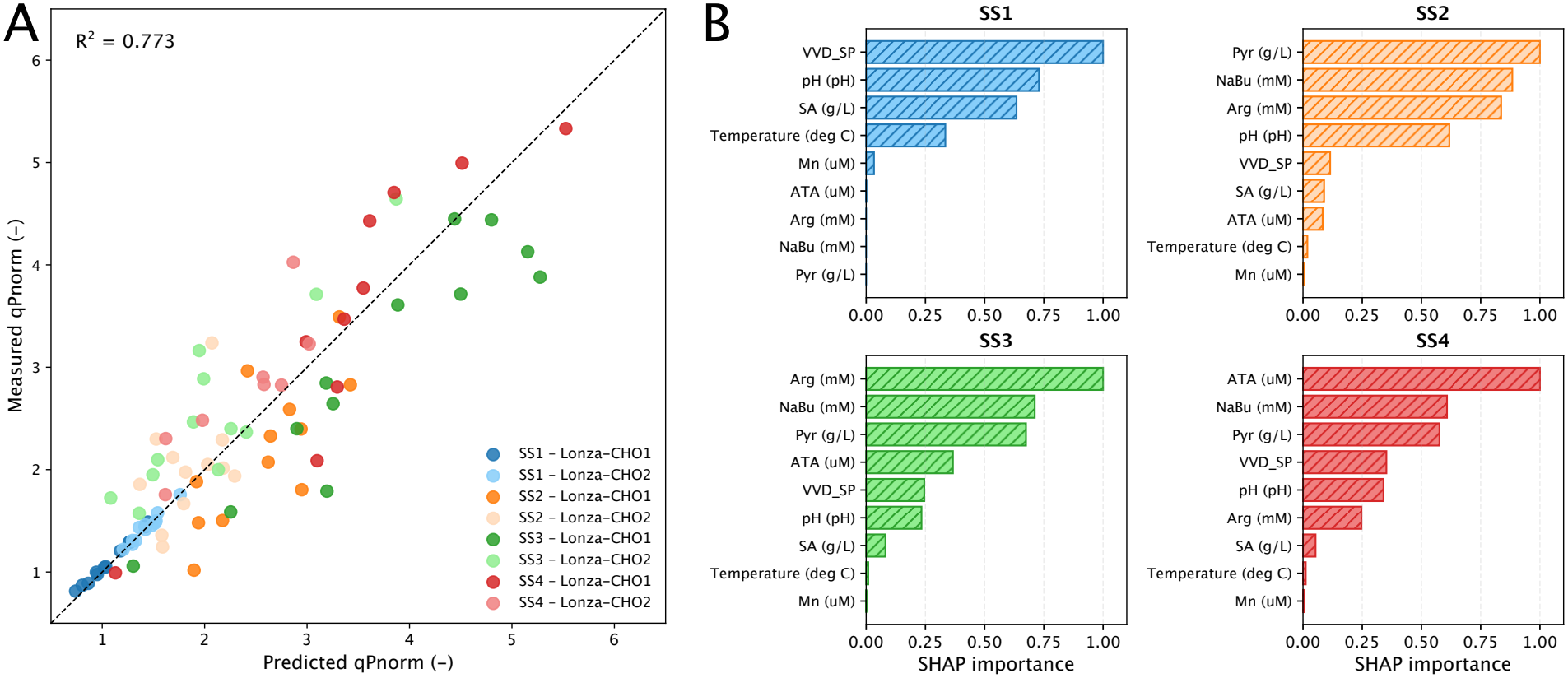
– Model performance and feature importance during progressive prediction of qP_norm_. Parity plot comparing predicted and experimentally measured qP_norm_ across four steady states, using predictions from the progressively retrained model. (A) Error bars represent the experimental standard deviation of qP_norm_ measurements. Colours denote steady state; dark and light shades distinguish 1D11 and 5B10, respectively. The dashed line indicates perfect agreement between predicted and measured values (y = x), and the coefficient of determination (R²) summarises overall model performance. Relative SHAP (SHapley Additive exPlanations) feature importance from regression models fitted separately at each steady state to aid interpretability of qP_norm_ predictions. (B) Mean absolute SHAP values were calculated for the nine active process parameters (Arg, ATA, Mn, NaBu, pH, Pyr, SA, temperature, and VVD_SP [perfusion rate]) and normalised within each steady state to the most influential variable (maximum importance = 1)

Productivity improvements were also observed when productivity was normalised to total cellular volume (qP_vol_) rather than cell number, confirming that the gains were not simply a consequence of increasing cell size (Figure S4). Likewise, space-time yield (STY), a key industrial performance metric reflecting product generation per reactor volume per day, increased approximately three- to four-fold across both cell lines (Figure S5). However, productivity gains were accompanied by reductions in viable cell concentration, viability, and growth rate (Figure S6, S7, S8), highlighting the trade-off between maximising cell-specific productivity and maintaining long-term culture robustness. Nevertheless, the results demonstrate that the gradient-based machine learning framework was able to consistently guide cultures towards regions of improved performance. Process trajectories showed coherent directional movement through the design space (Figure S3), suggesting that optimisation was guided by model recommendations rather than random drift alone. This behaviour was further corroborated by pairwise relationship analysis, demonstrating that successive experimental set-points increasingly concentrated within regions predicted to yield elevated cell-specific productivity as the optimisation campaign progressed (Figure S9). In comparison, *Bayesian optimisation (BO)* produced more modest improvements. However, this result should be interpreted cautiously, as substantially fewer bioreactors were assigned to the BO strategy, limiting both the rate of model refinement and the opportunity for uncertainty-guided exploration of the design space. Furthermore, the larger operating-condition changes proposed by BO may have imposed a greater adaptation burden on the cultures. Collectively, these findings suggest that incremental, *sensitivity-based (SB)* exploration is well suited for continuous optimisation of perfusion cultures, where maintaining process continuity is as important as identifying globally optimal conditions.

### 3.3 Validation campaign

A dedicated validation experiment was performed in Ambr® 250 to confirm that the productivity improvements observed during the optimisation campaign resulted from the identified process conditions rather than from biological drift, adaptation effects, or stress-induced artefacts. Two of the highest-performing optimisation trajectories, corresponding to bioreactors 3 (BR3) and 4 (BR4) from the optimisation campaign, were selected for validation. For each cell line, the operating conditions applied at the beginning of the optimisation campaign were directly compared with the final optimised conditions identified after four optimisation cycles (Figure 5A, 5C). Both conditions were evaluated in duplicate bioreactors to assess the robustness and reproducibility of the observed responses.

**Figure 5.**
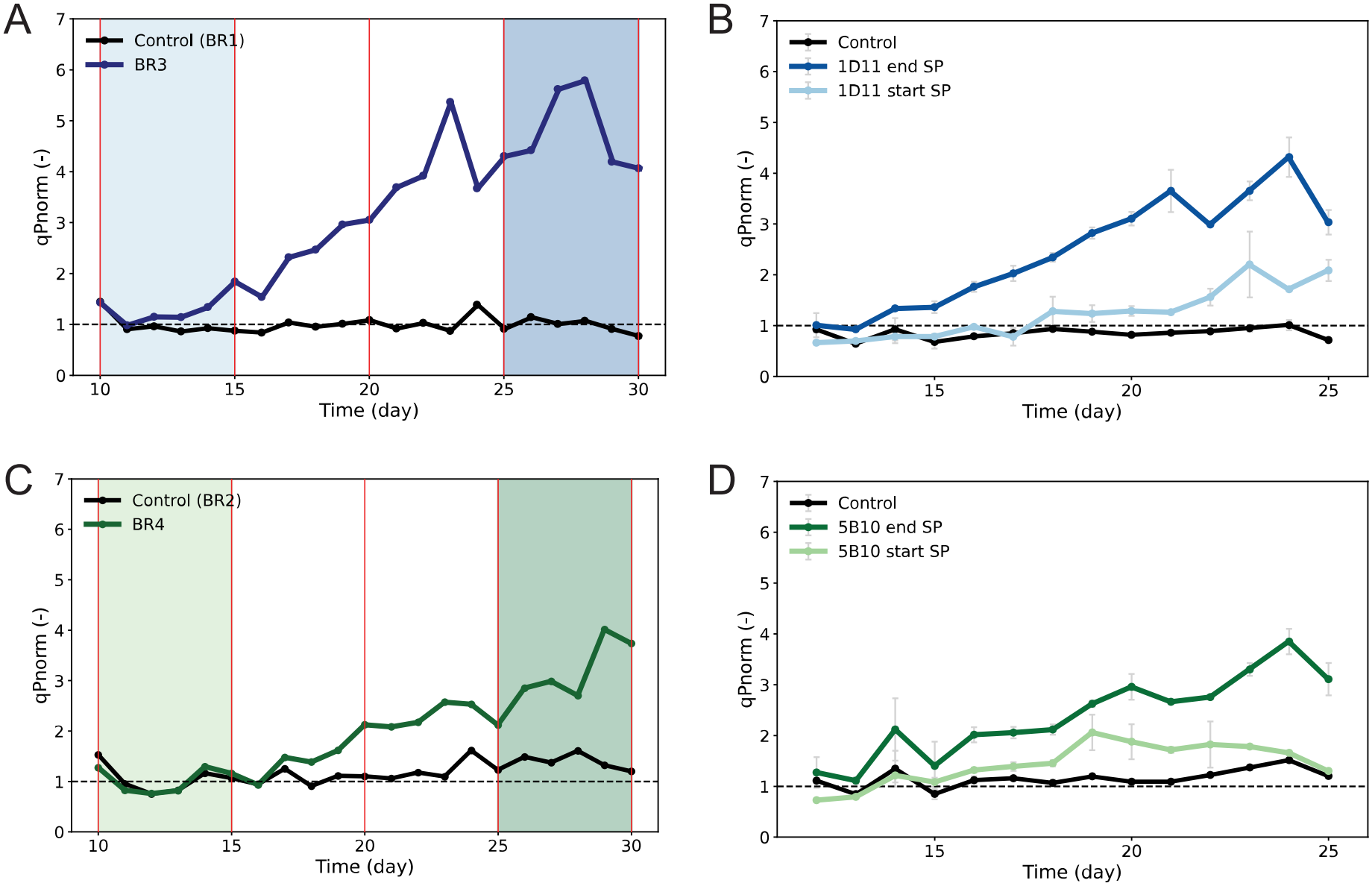
**–** Validation of optimisation-derived process conditions in 1D11 and 5B10 cell lines. qP_norm_ profiles during the optimisation campaign for 1D11 (A) and 5B10 (C). For each cell line, the best-performing culture from the optimisation round was identified, and the process conditions corresponding to the initial and final steady states were selected for validation. The set-point combinations evaluated are highlighted in blue for 1D11 and green for 5B10, with lighter and darker shades indicating the starting and final steady states, respectively, and values are reported in Table S4. Independent duplicate validation runs comparing the starting and final process conditions are shown for 1D11 (B) and 5B10 (D).

Rather than using bolus additions, the required media supplements were incorporated directly into preformulated media adding the new components as powder to basal medium before dissolution in water. This approach more closely resembles commercial bioprocess operations, where media are typically prepared in advance, while also avoiding transient concentration fluctuations associated with bolus dosing. As in previous experiments, all bioreactors were initially operated under common batch and growth conditions until reaching a target viable cell concentration of approximately 60 × 10^6^ cells mL^-1^. The dedicated media formulations and corresponding process set-points were then applied (Table S3), and cultures were maintained under steady-state conditions for approximately 15 days. Throughout this period, the process remained operationally stable. Control bioreactors exhibited highly consistent productivity profiles, comparable to those observed during the earlier campaign (black line in Figure 5B, 5D). This stability provided confidence that any differences observed between conditions resulted from the tested operating parameters rather than from run-to-run variability between cultures.

The validation results confirmed the benefits of the ML-guided optimisation strategy. For both cell lines, the final optimised conditions consistently outperformed the corresponding starting conditions used at the beginning of the optimisation campaign. A clear separation in cell-specific productivity (qP_norm_) was observed between the initial and optimised operating points, with agreement between replicate bioreactors (Figure 5B, 5D). The magnitude of the productivity gains followed the trend of those observed during the optimisation campaign, demonstrating that the identified improvements were reproducible when tested independently. Relative to the control conditions, the optimised operating points achieved approximately three- to four-fold higher qP_norm_, while maintaining roughly two-fold higher productivity than their respective starting conditions. Importantly, these gains were obtained under constant conditions and without the progressive parameter changes used during optimisation, demonstrating that the performance improvements were attributable to the optimised process settings themselves rather than to gradual adaptation effects occurring during the optimisation campaign. Again, this validation run highlighted the limitations of optimising a single productivity metric while neglecting other critical process performance attributes such as culture viability and growth rate in perfusion culture (Figure S10, S11). Consequently, although the optimised conditions substantially increased cell-specific productivity, these gains did not translate into improved space-time yield. These findings emphasise that the choice of optimisation objective is a critical determinant of success in ML-guided process development, as improvement of a surrogate performance metric does not necessarily result in overall process enhancement.

## 4 Conclusions

This study demonstrates that the proposed ECMO framework can autonomously and precisely steer perfusion cell culture towards genuinely improved operating conditions. The objective cell-specific productivity, normalised to control cultures, increased by up to approximately 4-fold for 1D11 and 3-fold for 5B10, identifying operating regions substantially superior to platform conditions. These gains were subsequently confirmed in dedicated validation experiments, demonstrating that the improvements reflected genuine changes in process performance rather than transient adaptation effects or model artefacts. A key enabler of this precision was the automated integration of online and offline process data into a unified database, allowing steady-state descriptors to be generated and models retrained rapidly enough to inform operating decisions within relevant process timescales. This capability distinguishes the framework from optimisation strategies that rely on slower, manually curated data pipelines.

From a modelling perspective, the machine-learning models functioned as decision-support tools rather than mechanistic representations of the process: their value lay not in perfectly predicting productivity, but in capturing the local structure of the response surface well enough to guide sequential experimental decisions. The rolling retraining strategy enabled progressive refinement of the surrogate model as new observations accumulated, despite the limitations inherent to associative, non-causal, tree-based models. Notably, prediction accuracy declined during later optimisation cycles despite the increasing volume of training data. This deterioration likely reflects the combined effects of process drift and the progressive introduction of previously unexplored media-factor combinations, which moved the cultures beyond the regions of design space most strongly represented in the historical training data. While incorporation of the newly generated observations was essential for adapting the model to these new operating conditions, the sparsity and increased variability of the incoming data may initially have introduced uncertainty faster than it could be resolved through continued experimentation.

The framework was built on the assumption that, within a defined operating region, perfusion cultures behave as approximately memoryless systems, with steady-state characteristics determined primarily by the currently applied conditions rather than the sequence of preceding perturbations. The successful rolling optimisation supports this assumption across most of the explored design space. However, reductions in viability, growth rate, and viable cell concentration at the highest-performing conditions suggest the approximation weakens as cultures are pushed towards extreme regimes. This also highlighted a broader trade-off: conditions that maximised cell-specific productivity were not necessarily those that maximised overall process performance once viability, growth rate, and space-time yield (STY) were considered jointly. Although culture viability was incorporated into the optimisation target β, future work should pursue more sophisticated multi-objective strategies capable of explicitly balancing these competing objectives, or alternatively target a more global process metric like STY or volumetric productivity.

Overall, these results establish a practical foundation for digital bioprocessing workflows and a pathway towards increasingly autonomous process optimisation. In particular, the ability to systematically explore novel productivity-enhancing strategies may enable the identification of less aggressive operating conditions and media interventions than those traditionally employed, reducing reliance on productivity enhancers with known detrimental effects on culture health, such as sodium butyrate, while maintaining comparable performance gains.

## Author contributions

MP, CB, and CJ conceived and conceptualised the study. CL, PW, RB, NB, HP, IC and SA performed the experimental work. MP contributed to experimental design and supported experimental activities. MP and CB designed the machine learning framework, and CB developed the data processing pipeline, from data collection to model predictions. MP and CB curated the data, performed the analyses, and wrote the manuscript. AD, CJ and TKV supervised the project. All authors reviewed, revised, and approved the final manuscript.

## Acknowledgements

The authors would like to thank the PD&T unit at Lonza, Slough, United Kingdom for supporting the laboratory activities of the project. This research did not receive any specific grant from funding agencies in the public, commercial, or not-for-profit sectors.

## Data availability

Data are available upon request and subject to Lonza review. Confidentiality and proprietary restrictions will apply.

