## Supplemental Information for "Automated Optimisation of Bioprocesses Using Machine Learning and Sequential Steady States in Perfusion Culture"

[*] correspondence to: thomas.villiger@fhnw.ch

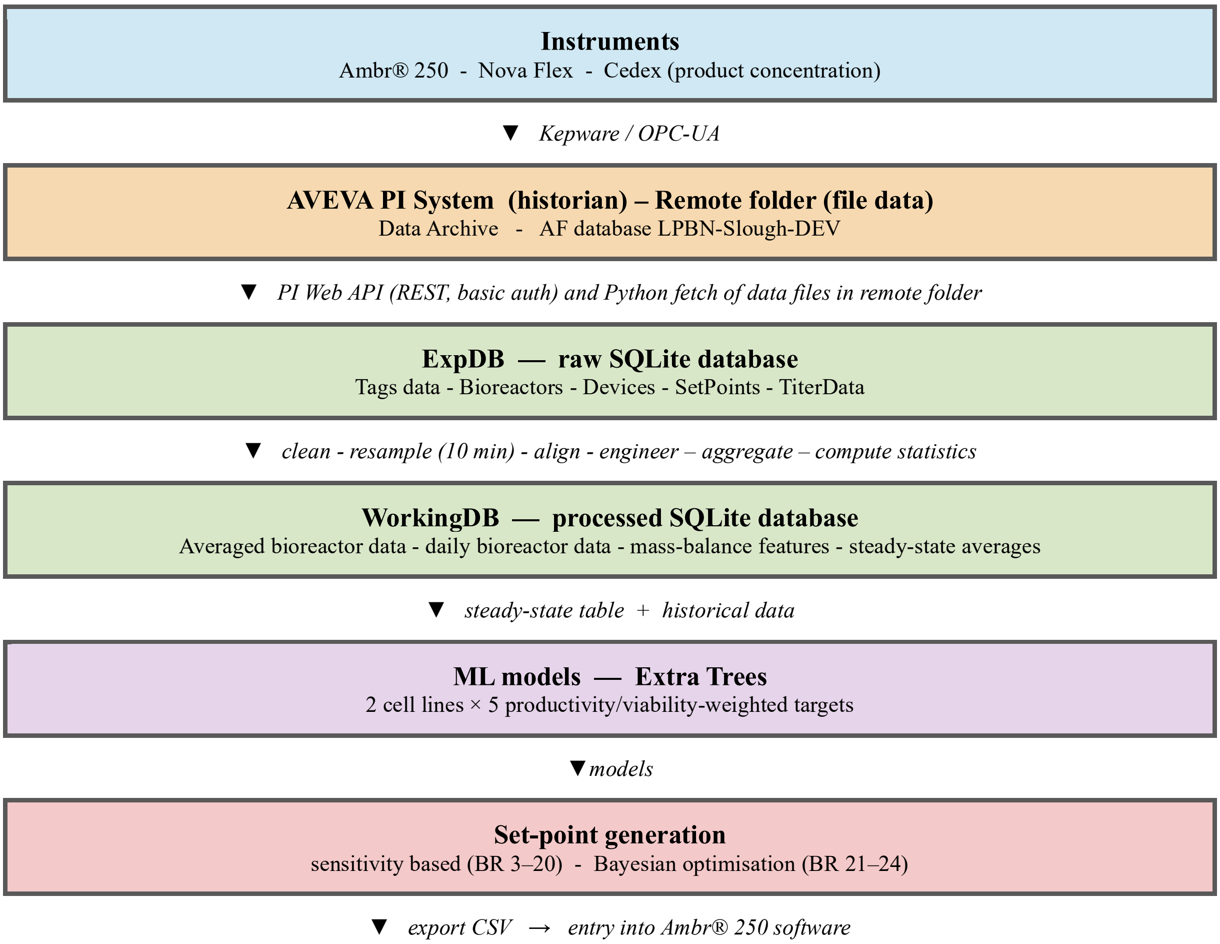

**Figure S1** – Overview of the data-integration architecture. Online data from the Ambr® 250 and Nova Flex is pushed to the Aveva® PI System and retrieved by the supervisory pipeline through the PI Web API into the raw ExpDB. File data is retrieved using ad-hoc Python scripts. Python-based cleaning, alignment, daily and steady-state aggregation and mass-balance feature engineering populate the processed WorkingDB; machine-learning models then generate the next steady-state set-points, using both the sensitivity-based strategy and *Bayesian optimisation*, which are then exported and entered manually into the Ambr® 250 computer (the feedback loop is not automated).

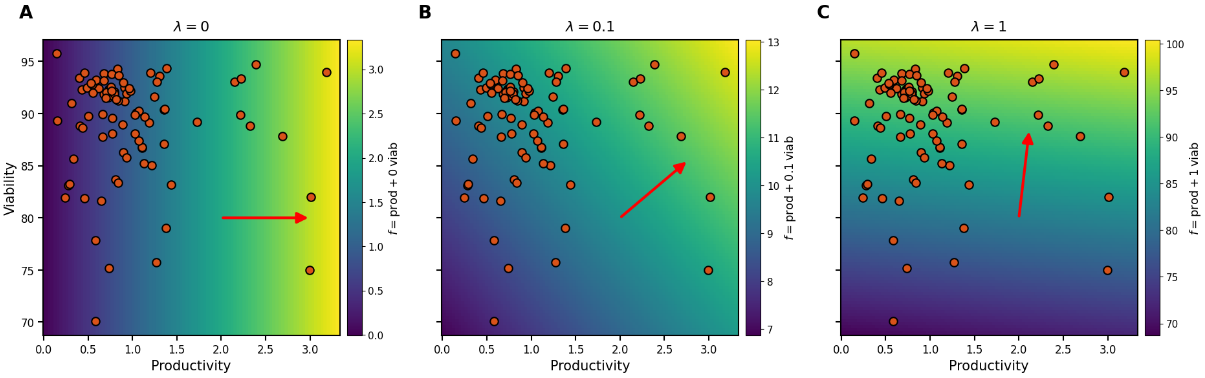

**Figure S2** – Effect of the viability weighting factor $t$ on the optimisation objective function, $\beta$. Historical data are shown in red. The background colour represents the value of $\beta$ calculated with $\lambda = 0$ (A), $\lambda = 0.1$ (B), and $\lambda = 1$ (C). When $\lambda = 0$, the objective is driven exclusively by productivity, and conditions with low viability may still be assigned high objective values. Conversely, when $\lambda = 1$, viability dominates the objective function, reducing the influence of productivity. An intermediate value of $\lambda = 0.1$ provided the most balanced trade-off between productivity and viability, as indicated by the arrow highlighting the direction in which both metrics increase simultaneously. This value was therefore selected for subsequent optimisation studies.

**Table S1 -** Active (manipulated) and passive (measured) process variables collected from the Ambr® 250 platform and aggregated into the database. Variables indicated in the table were used as model inputs for prediction of the objective function β.

| | **Variable** | **Role** | **Model** | **Frequency ($d^{-1}$)** | **Down sampled** |
| --- | --- | --- | --- | --- | --- |
| **1** | Ammonia (mM) | Passive | Train | 1 | |
| **2** | Arginine (mM) | Active | Train | (no readout) | |
| **3** | Aurintricarboxylic acid (µM) | Active | Train | (no readout) | |
| **4** | Average diameter (µm) | Passive | Train | 1 | |
| **5** | Bleed total volume (mL) | Passive | Train | 14400 | Yes |
| **6** | Calcium (mM) | Passive | Train | 1 | |
| **7** | Cell viability (%) | Passive | Target | 1 | |
| **8** | CO2 flow (mL $min^{-1}$) | Passive | Train | 14400 | Yes |
| **9** | DOT (%) | Fixed | Not used | 14400 | Yes |
| **10** | Glucose (mM) | Passive | Train | 1 | |
| **11** | Glutamate (mM) | Passive | Train | 1 | |
| **12** | Glutamine (mM) | Passive | Train | 1 | |
| **13** | Growth rate ($day^{-1}$) | Passive | Train | 1 | |
| **14** | Lactate (mmol $L^{-1}$) | Passive | Train | 1 | |

| | **Variable** | **Role** | **Model** | **Frequency ($d^{-1}$)** | **Down sampled** |
|---|---|---|---|---|---|
| **15** | mAaP conc. (mg $L^{-1}$) | Passive | Not used | 1 | |
| **16** | mAaS conc. (mg $L^{-1}$) | Passive | Not used | 1 | |
| **17** | Manganese (µM) | Active | Train | (no readout) | |
| **18** | N2 flow (mL $min^{-1}$) | Passive | Train | 14400 | Yes |
| **19** | O2 flow (mL $min^{-1}$) | Passive | Train | 14400 | Yes |
| **20** | Osmolality (mOsm $kg^{-1}$) | Passive | Train | 1 | |
| **21** | pCO2 (mmHg) | Passive | Train | 1 | |
| **22** | pH (pH) | Active | Train | 14400 | Yes |
| **23** | pO2 (mmHg) | Passive | Train | 1 | |
| **24** | Potassium (mM) | Passive | Train | 1 | |
| **25** | Pyruvate (mg $L^{-1}$) | Active | Train | (no readout) | |
| **26** | qAmmonia (pmol $cell^{-1}$ $d^{-1}$) | Passive | Train | 1 | |
| **27** | qGlucose (pmol $cell^{-1}$ $d^{-1}$) | Passive | Train | 1 | |
| **28** | qGlutamate (pmol $cell^{-1}$ $d^{-1}$) | Passive | Train | 1 | |
| **29** | qGlutamine (pmol $cell^{-1}$ $d^{-1}$) | Passive | Train | 1 | |
| **30** | qLactate (pmol $cell^{-1}$ $d^{-1}$) | Passive | Train | 1 | |
| **31** | qPcell (g $cell^{-1}$ $d^{-1}$) | Passive | Not used | 1 | |
| **32** | qPnorm (-) | Passive | Target | 1 | |
| **33** | Sodium (mM) | Passive | Train | 1 | |
| **34** | Sodium butyrate (mM) | Active | Train | (no readout) | |
| **35** | Stirring speed (rpm) | Fixed | Not used | 14400 | Yes |
| **36** | Succinic acid (mg $L^{-1}$) | Active | Train | (no readout) | |
| **37** | Temperature (deg C) | Active | Train | 14400 | Yes |
| **38** | VCC | Passive | Train | 1 | |
| **39** | VCV | Passive | Train | 1 | |
| **40** | VVD | Active | Train | 14400 | Yes |

**Table S2** - Stock solutions of feed supplements used during media optimisation experiments and administered as bolus additions.

| Supplement | Chemical name | CAS number | Stock concentration |
| --- | --- | --- | --- |
| Pyr | Sodium pyruvate | 113-24-6 | 200 g $L^{-1}$ |
| SA | Disodium succinate (sodium succinate dibasic) | 150-90-3 | 100 g $L^{-1}$ |
| Mn | Manganese chloride tetrahydrate ($MnCl_2 \cdot 4H_2O$) | 13446-34-9 | 200 μM |
| Arg | L-Arginine monohydrochloride | 1119-34-2 | 500 mM |
| ATA | Aurintricarboxylic acid ammonium salt | 569-58-4 | 20 mM |
| NaBu | Sodium butyrate | 156-54-7 | 1 M |

**Table S3** - Setpoints of process parameters (pH, temperature, VVD) and normalised additional concentrations of components supplemented to the basal medium for the validation runs with 1D11 and 5B10.

| | | pH | Temp | VVD | Pyr (norm.) | SA (norm.) | Mn (norm.) | Arg (norm.) | ATA (norm.) | NaBu (norm.) |
| --- | --- | --- | --- | --- | --- | --- | --- | --- | --- | --- |
| **CHO1** | Control | 6.90 | 36.50 | 1.00 | - | - | - | - | - | - |
| | Start | 7.17 | 36.02 | 0.60 | 0.10 | 0.2875 | 0.52 | 0.078 | 0.0158 | 0.56 |
| | End | 7.21 | 37.00 | 1.12 | 0.60 | 0.45 | 0.37 | 0.636 | 1 | 0.775 |
| **CHO2** | Control | 6.90 | 36.50 | 1.00 | - | - | - | - | - | - |
| | Start | 6.97 | 36.27 | 0.62 | 0.20 | 0.35 | 0.42 | 0.278 | 0.0158 | 0.31 |
| | End | 7.14 | 36.96 | 1.02 | 0.55 | 0.45 | 0.32 | 0.436 | 0.9723 | 0.775 |

**Table S4 -** Comparison of regression models for prediction of normalised productivity from historical process data. Regression models were screened using the LazyPredict library (https://lazypredict.readthedocs.io/) to identify suitable algorithms for predicting $qP_{norm}$. The test and training dataset consisted of historical in-house perfusion process data generated with the same CHO cell lines used in the experimental campaigns described in this work. Performance metrics were calculated on an independent random test subset (1:5 split) following feature standardisation. Models are ranked according to predictive performance, with the highest $R^2$ and lowest RMSE indicating the most accurate models.

| Rank | Model | $R^2$ | RMSE |
| --- | --- | --- | --- |
| 1 | ExtraTreesRegressor | 0.494 | 0.620 |
| 2 | LassoCV | 0.490 | 0.623 |
| 3 | LassoLarsCV | 0.489 | 0.623 |
| 4 | LarsCV | 0.489 | 0.623 |
| 5 | PoissonRegressor | 0.447 | 0.648 |
| 6 | HistGradientBoostingRegressor | 0.446 | 0.649 |
| 7 | SGDRegressor | 0.430 | 0.658 |
| 8 | BayesianRidge | 0.427 | 0.660 |
| 9 | TweedieRegressor | 0.382 | 0.686 |
| 10 | GammaRegressor | 0.374 | 0.690 |
| 11 | RandomForestRegressor | 0.265 | 0.748 |
| 12 | AdaBoostRegressor | 0.256 | 0.752 |
| 13 | ElasticNetCV | 0.250 | 0.755 |
| 14 | BaggingRegressor | 0.238 | 0.761 |
| 15 | GradientBoostingRegressor | 0.011 | 0.867 |

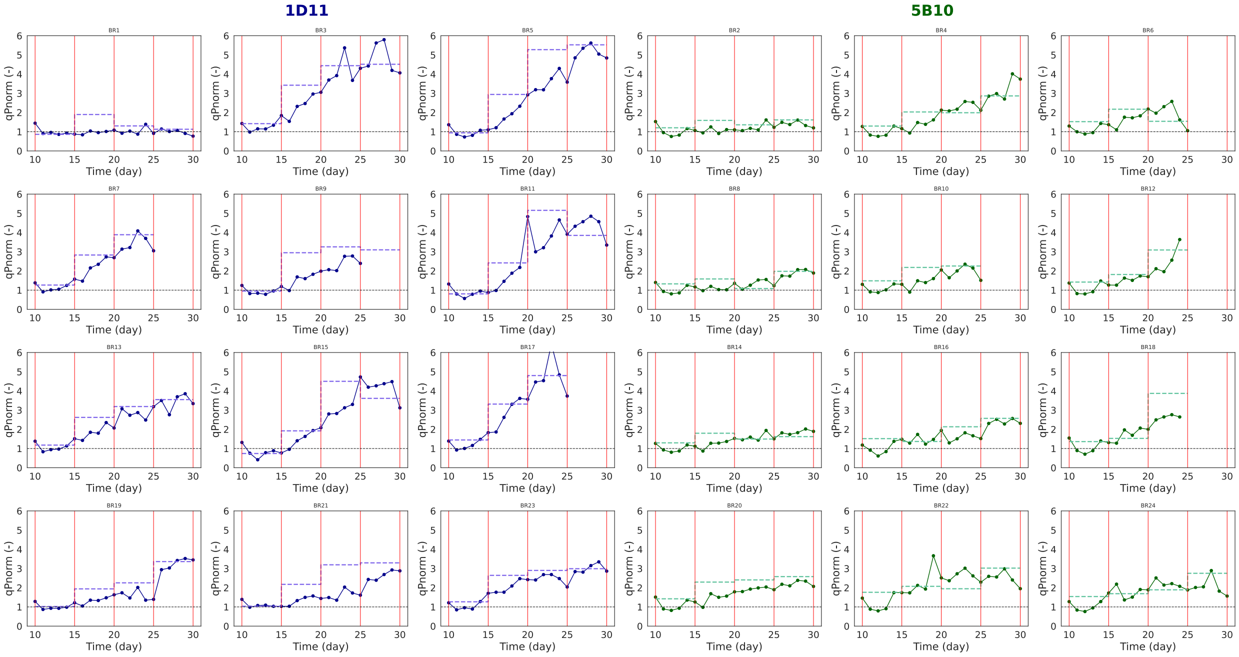

**Figure S3** – Normalised cell specific productivity ($qP_{norm}$) profiles over time for the optimisation campaign, shown separately for the two cell lines investigated (1D11 and 5B10). Dashed lines represent the model-predicted $qP_{norm}$ values associated with the imposed setpoint in each steady state and provide the expected process target under steady-state conditions. Vertical lines indicate transitions between the four steady states. The first nine days represent the approach phase toward steady state. Steady State 1 spans days 9-14; Steady State 2 spans days 15-19; Steady State 3 covers days 20-24; and Steady State 4 begins on day 25 and continues thereafter.

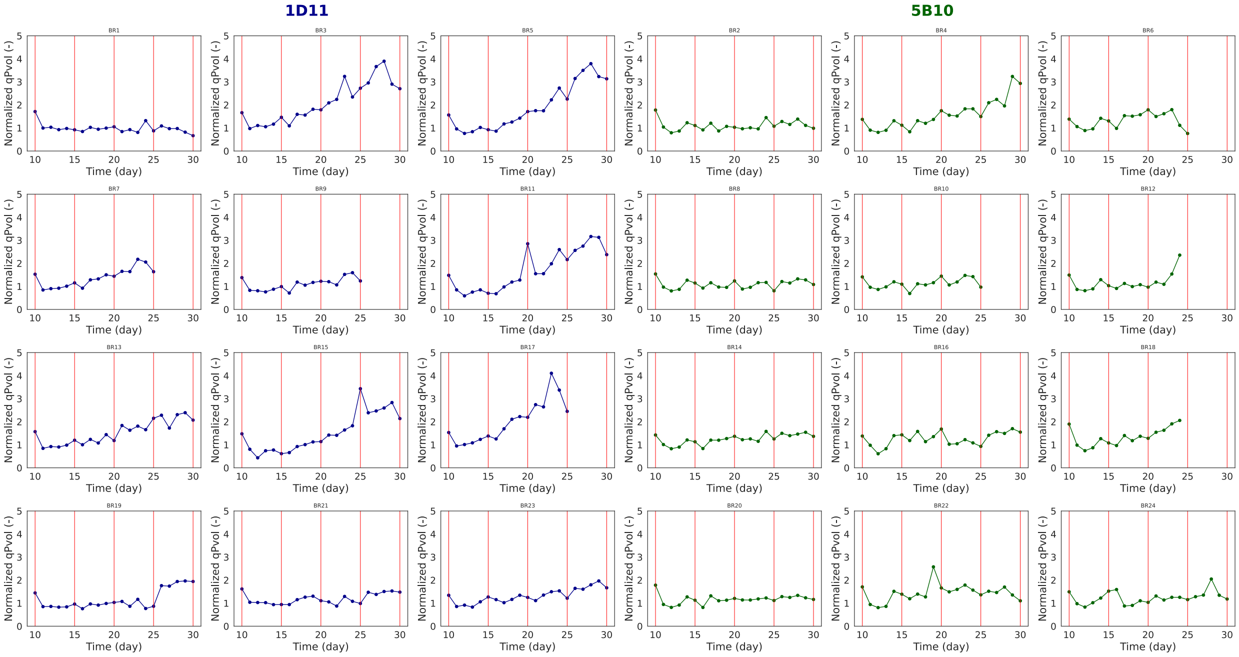

**Figure S4 –** Normalised volumetric productivity ($qP_{vol}$) profiles over time for the optimisation campaign, shown separately for the two cell lines investigated (1D11 and 5B10). $qP_{vol}$ values were normalised to account for differences in baseline productivity between cell lines (using BR1 and BR2 as references, respectively). Vertical lines indicate transitions between the four steady states. The first nine days represent the approach phase toward steady state. Steady State 1 spans days 9-14; Steady State 2 spans days 15-19; Steady State 3 covers days 20-24; and Steady State 4 begins on day 25 and continues thereafter.

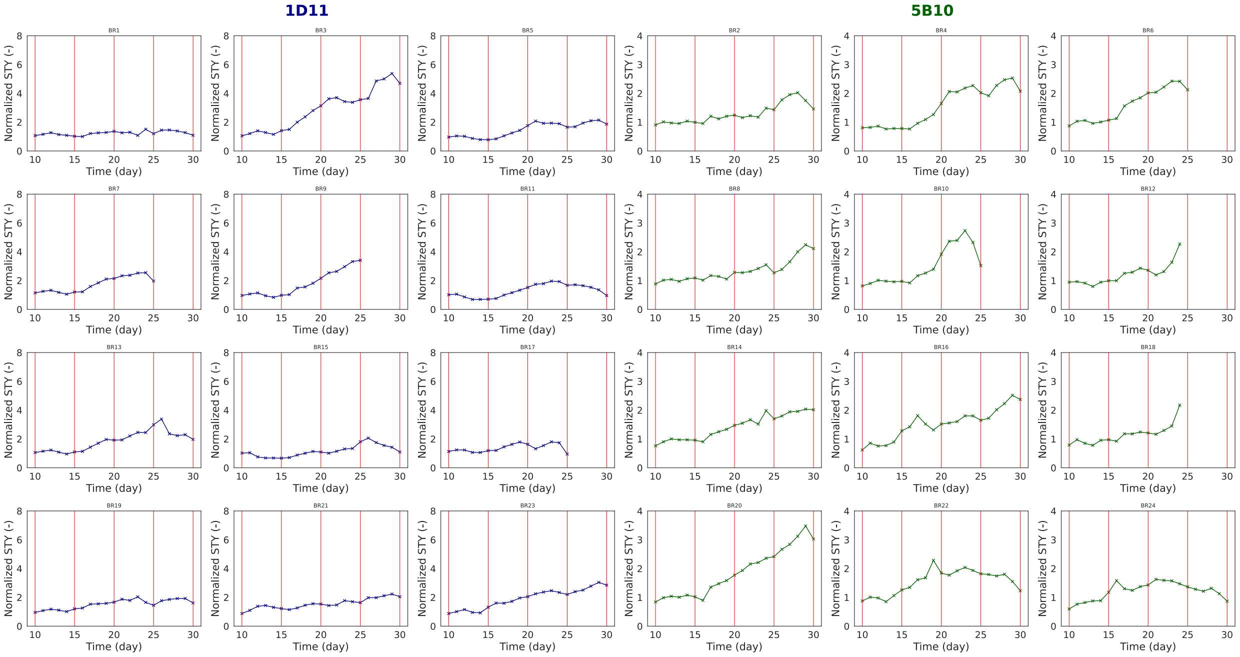

**Figure S5** – Normalised space-time yield (STY) profiles over time for the optimisation campaign, shown separately for the two cell lines investigated (1D11 and 5B10). STY values were normalised to account for differences in baseline productivity between cell lines (using BR1 and BR2 as references, respectively). Vertical lines indicate transitions between the four steady states. The first nine days represent the approach phase toward steady state. Steady State 1 spans days 9-14; Steady State 2 spans days 15-19; Steady State 3 covers days 20-24; and Steady State 4 begins on day 25 and continues thereafter.

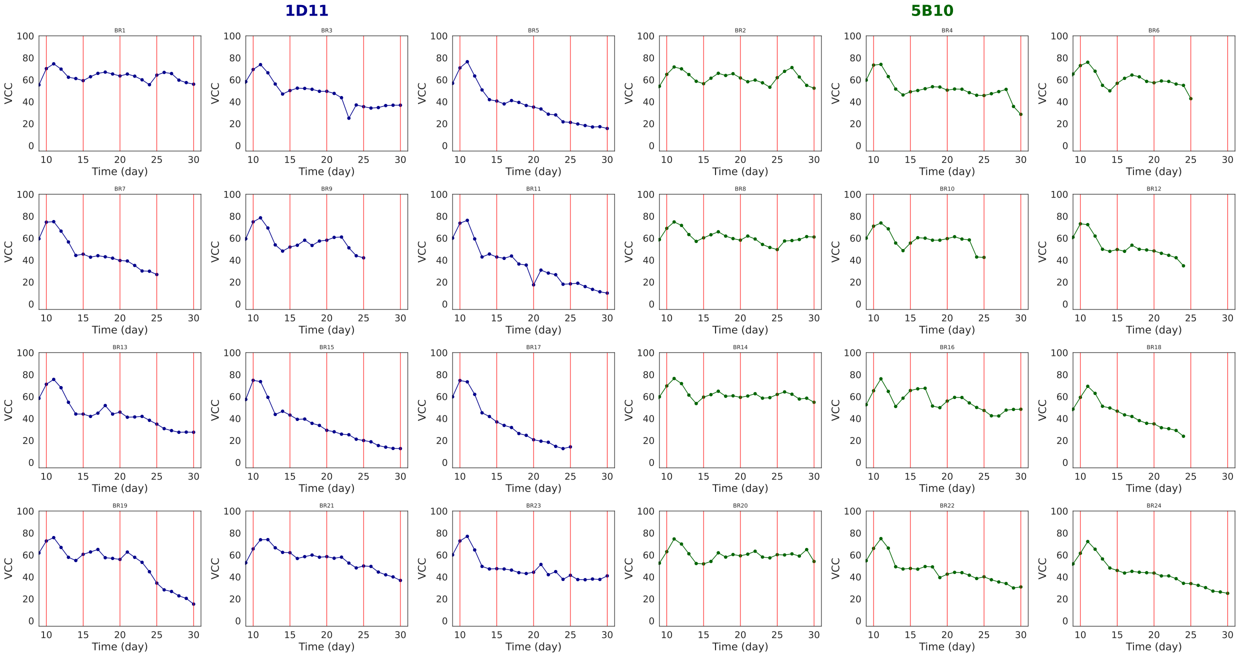

**Figure S6 –** Viable cell concentration (VCC) profiles in $10^6$ cell $mL^{-1}$ over time for the optimisation campaign, shown separately for the two cell lines investigated (1D11 and 5B10). Vertical lines indicate transitions between the four steady states. The first nine days represent the approach phase toward steady state. Steady State 1 spans days 9-14; Steady State 2 spans days 15-19; Steady State 3 covers days 20-24; and Steady State 4 begins on day 25 and continues thereafter.

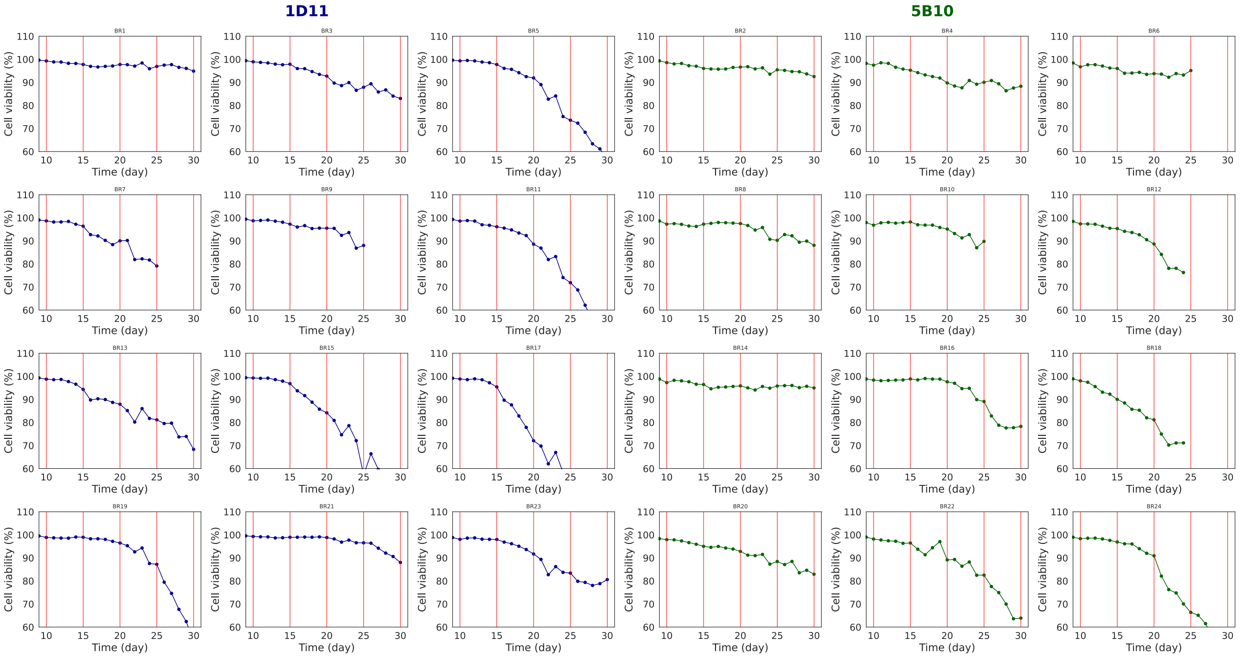

**Figure S7 –** Cell viability (%) profiles over time for the optimisation campaign, shown separately for the two cell lines investigated (1D11 and 5B10). Vertical lines indicate transitions between the four steady states. The first nine days represent the approach phase toward steady state. Steady State 1 spans days 9-14; Steady State 2 spans days 15-19; Steady State 3 covers days 20-24; and Steady State 4 begins on day 25 and continues thereafter.

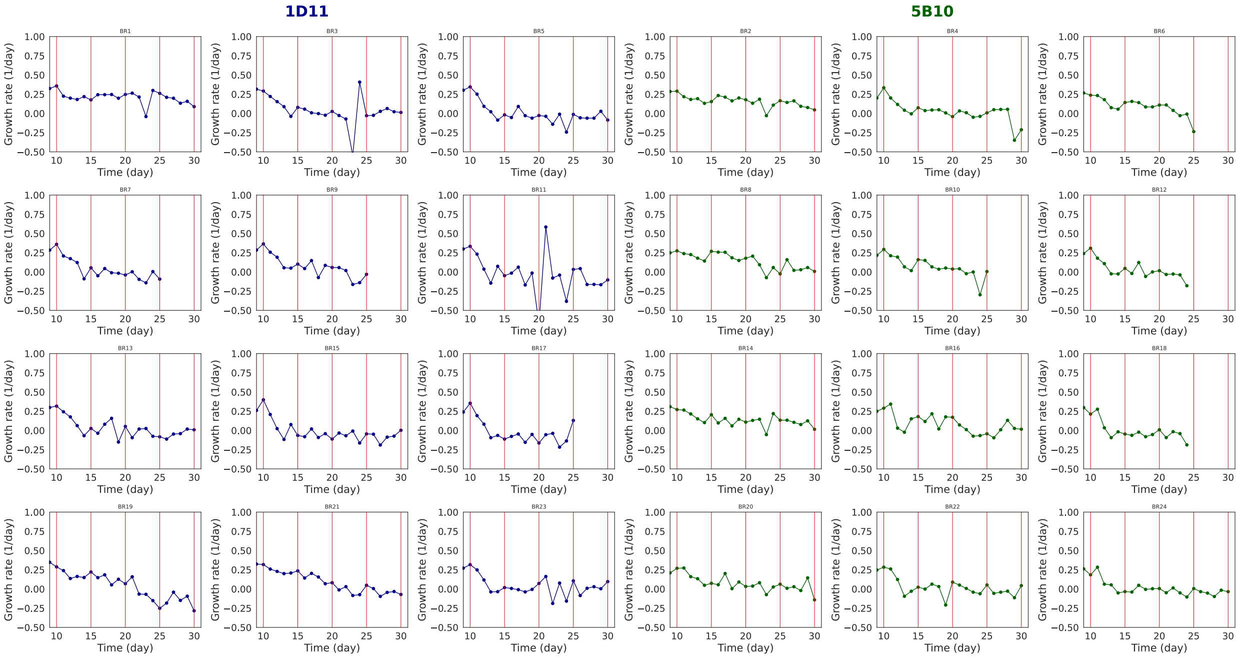

**Figure S8** – Specific growth rate profiles over time for the optimisation campaign, shown separately for the two cell lines investigated (1D11 and 5B10). Vertical lines indicate transitions between the four steady states. The first nine days represent the approach phase toward steady state. Steady State 1 spans days 9-14; Steady State 2 spans days 15-19; Steady State 3 covers days 20-24; and Steady State 4 begins on day 25 and continues thereafter.

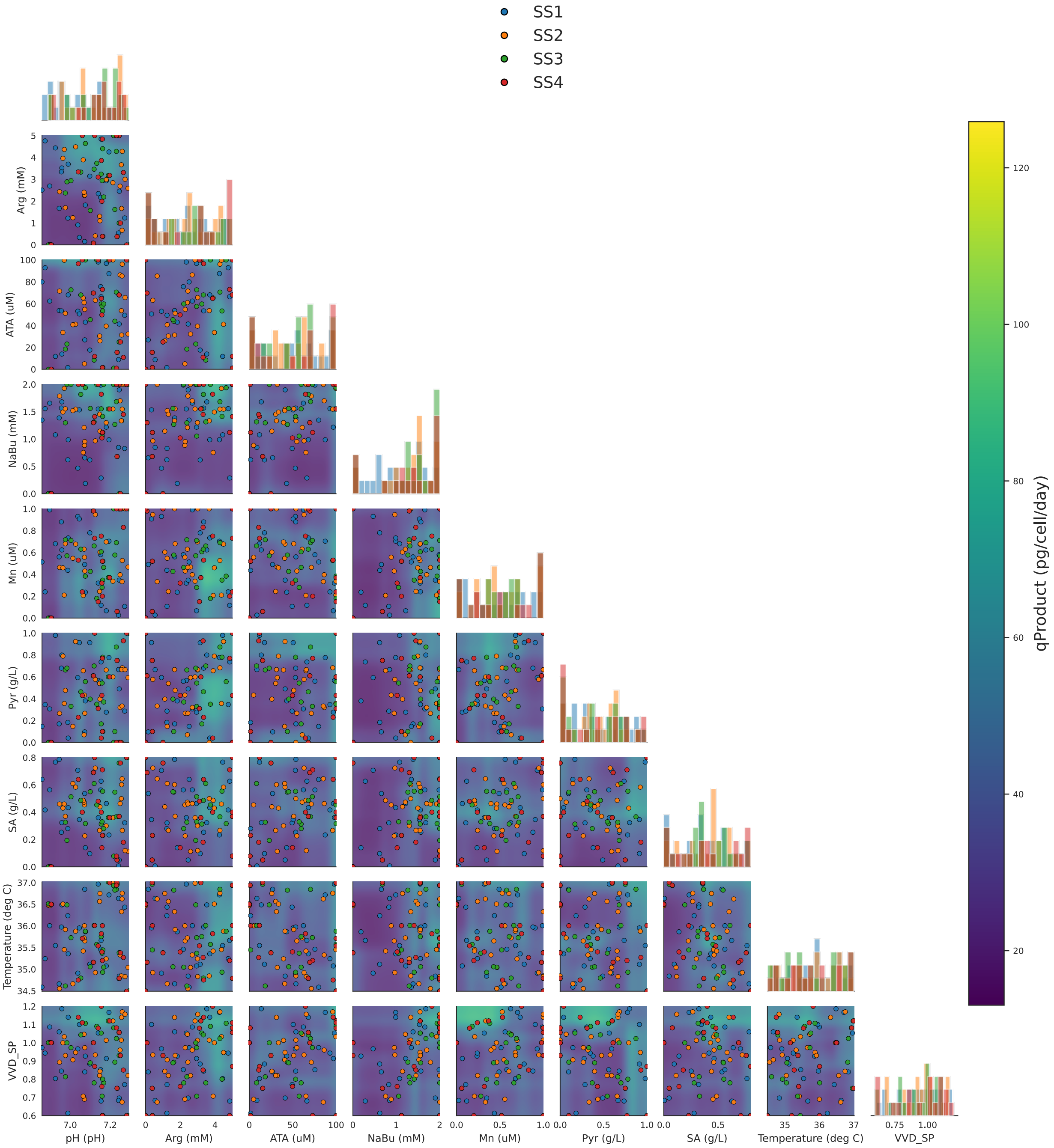

**Figure S9 –** Pairwise relationships among the three process parameters and six medium components investigated during the optimisation campaign. Each point represents an experimental condition and is coloured according to the corresponding steady-state phase (SS1-SS4), reflecting the iterative modifications implemented throughout the ECMO optimisation process. Background contours depict the ML-based regression model predictions for cell-specific productivity ($qP_{norm}$, %), with warmer colours indicating higher predicted productivity. Diagonal panels show the marginal distributions of the respective process parameters and medium components.

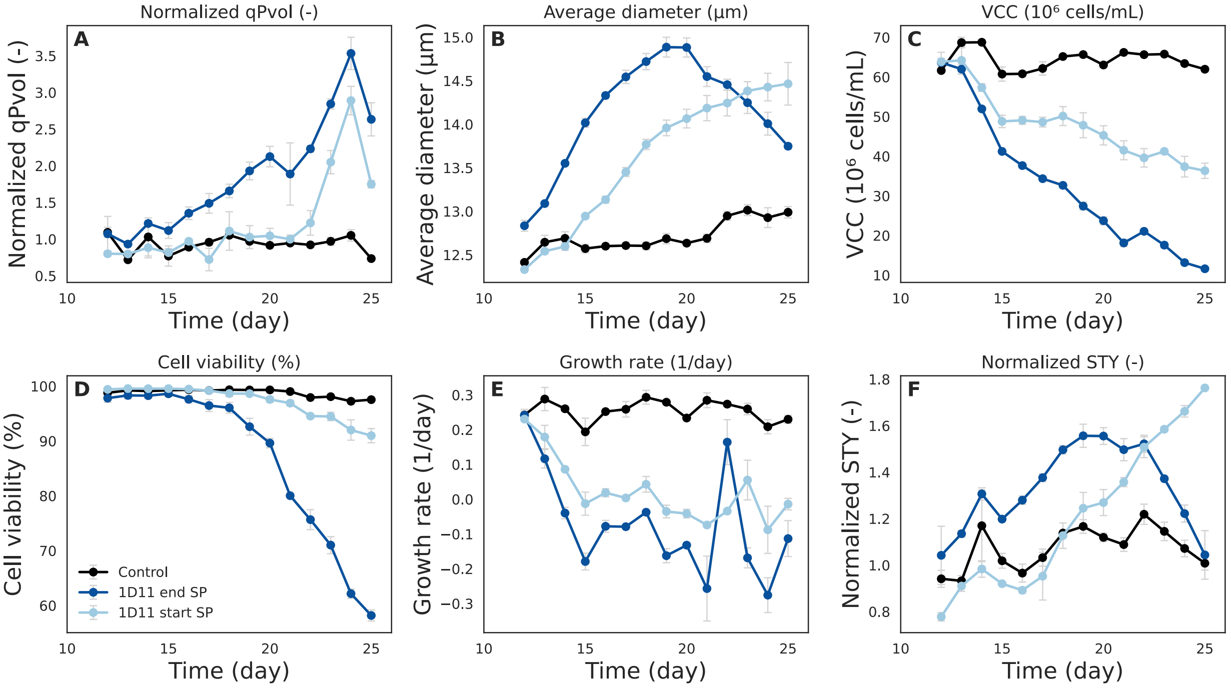

**Figure S10 -** Process performance metrics during validation of optimisation-derived conditions in 1D11. Time-course profiles of normalised volumetric productivity (A), average cell diameter (B), viable cell concentration (VCC; C), cell viability % (D), growth rate (E), and normalised space-time yield (STY; F) for the control process and the start and end process conditions selected from the optimisation campaign. Data represent the mean ± SD of duplicate bioreactors.

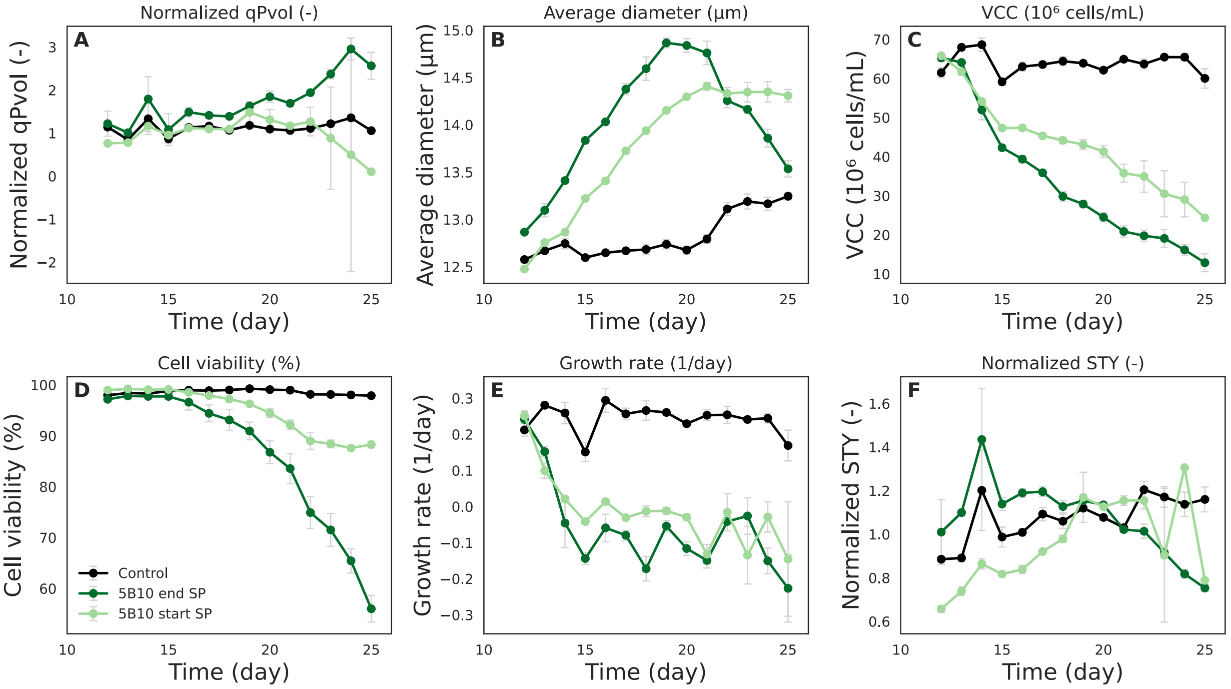

**Figure S11 -** Process performance metrics during validation of optimisation-derived conditions in 5B10. Time-course profiles of normalised volumetric productivity (A), average cell diameter (B), viable cell concentration (VCC; C), cell viability % (D), growth rate (E), and normalised space-time yield (STY; F) for the control process and the start and end process conditions selected from the optimisation campaign. Data represent the mean ± SD of duplicate bioreactors**.**
